# Competitive X chromosome skew modulates X-linked trait manifestation

**DOI:** 10.64898/2026.12.20.775599

**Authors:** Teresa Buenaventura, Ilinca Patrascan, James King, Hyunjin Shin, Philip Boone, Amanda G Fisher, Matthias Merkenschlager

## Abstract

X-linked mutations cause ∼600 diseases^1^ and their impact is sex-specific as XY males have a single X-chromosome while XX females have two. Although an extra X chromosome copy can be advantageous, heterozygous females nevertheless remain susceptible, and the impact of X-linked mutations differs greatly between individuals^2–4^. Variability arises from X chromosome inactivation^5–8^ (XCI). XCI creates a mosaic of clones that selectively express genetic variants located on either X chromosome. Disease manifestation broadly correlates with the proportion of cells that express a given mutation from their active X chromosome^2–4,9–12^, but the mechanisms that drive non-random X chromosome usage remain largely obscure. Here we show, using three complementary disease models, that cell competition can determine the phenotypic impact of X-linked mutations. Interestingly, variants that drive competition may not act in disease-related pathways and need not even be expressed in the same cells as the disease alleles they control. Competitive X chromosome skew provides a potential explanation for inter-individual variability in the manifestation of X-linked traits.

## Main

How genotype defines phenotype is a fundamental question in human biology. X linked genetic variation is of particular interest in this regard as, in contrast to XY males, XX females have two X chromosomes. X-linked sequence variants cause ∼600 diseases^1^ and an extra copy can therefore be advantageous. Nevertheless, the phenotypic manifestation of X-linked mutations differs greatly between female individuals^2–4^. To illustrate, while the majority of females with heterozygous X-linked *DMD* or *HPRT1* mutations remain clinically unaffected, a percentage develop muscular dystrophy^10,13^ or Lesch-Nyhan disease^14–20^, respectively. Such inter-individual variability is thought to arise from X chromosome inactivation (XCI). Random inactivation of one X-chromosome in each XX cell occurs in the early female embryo and is clonally propagated. As a result, XCI creates a mosaic of cells that selectively express genetic variants located on one or the other X chromosome^5–8,21^ (Fig.1a). Although XCI is inherently stochastic^5–8^, the proportions of cells that express each X chromosome in disease-relevant tissues are often unequal^2,9^. The mechanisms that drive such non-random - or skewed - X chromosome usage remain largely obscure. Non-random use of X chromosomes matters, as female individuals with clinical signs of heterozygous X-linked disease mutations tend to favour the X chromosome that harbours the disease allele^2–4, 9–12^ (Fig. 1b).

**Figure 1.**
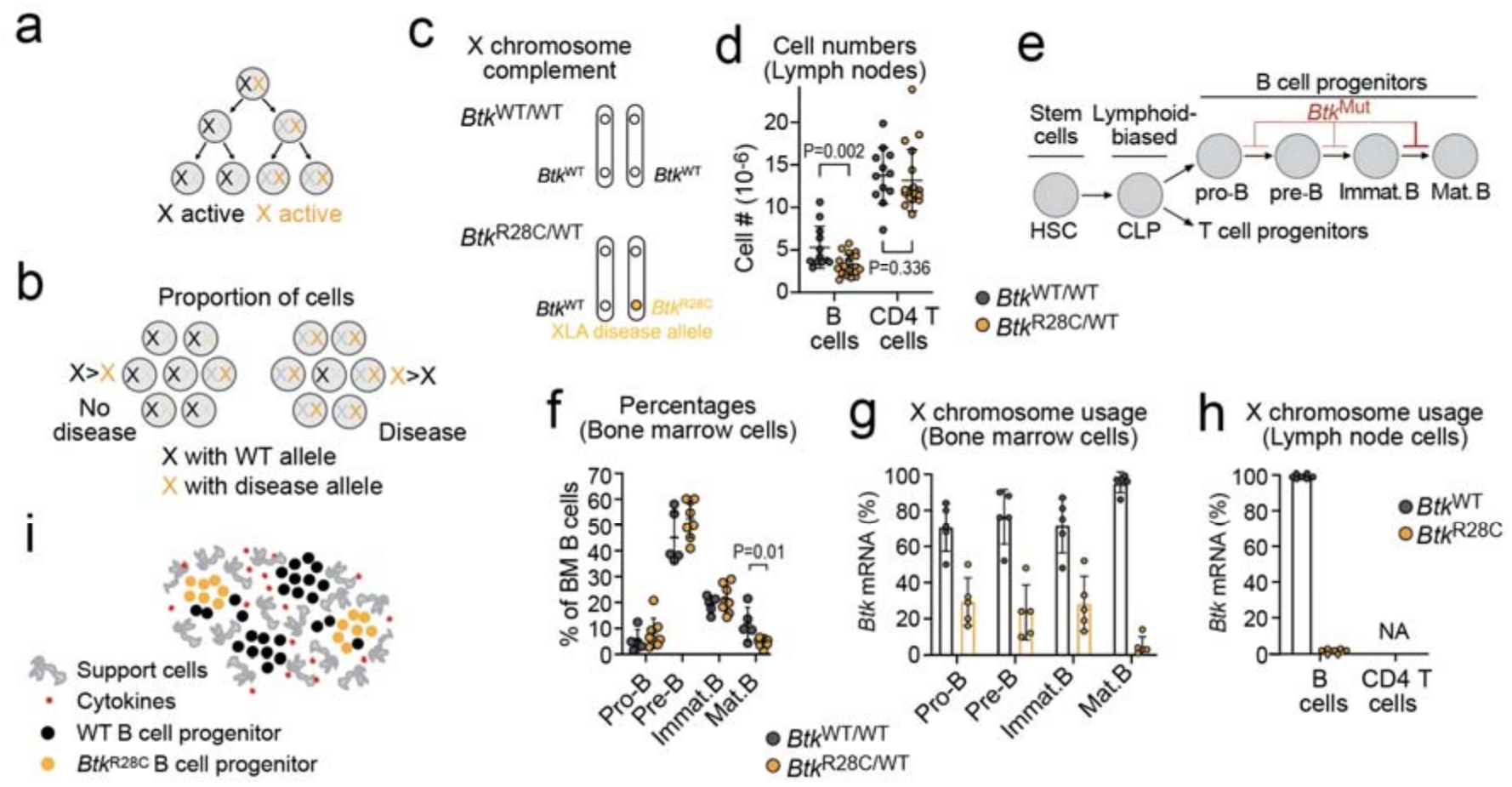
Mild B-cell deficiency in female carriers of the *Btk*^R28C^ disease allele in a mouse model of XLA. a, X chromosome inactivation (XCI) randomly silences most genes located on one of the 2 X chromosomes at the cellular level. As a result, each XX cell has only a single active copy of X-linked genes that undergo XCI. Therefore, females are mosaics of cells that express distinct sets of X-linked variants in a mutually exclusive fashion. b, X chromosome usage can determine the manifestation of X linked traits. An important determinant of whether an X-linked trait manifests in any given XX individual or not is the proportion of cells that express the variant that encodes this trait. For the manifestation of X-linked disease, this means it matters how many cells of a disease-relevant tissue, cell type, or differentiation state express an X-linked disease mutation^2^. c, X chromosome complement of control (*Btk*^WT^) and heterozygous *Btk*^R28C^ female mice d, Mature B- and T cell numbers recovered from the lymph nodes of individual wild-type and heterozygous *Btk*^R28C/WT^ female mice. See Extended Data Fig. 1a for gating strategy. Stats: 1-tailed unpaired T-test. e, Role of BTK in B cell development^33,34,41^. Due to partial redundancy of BTK with TEC and BLNK/SLP65 tyrosine kinases in mouse, the block in B cell development occurs slightly later than in human^33,34^. f, B cell development in individual *Btk*^WT/R28C^ versus *Btk*^WT/WT^ control female mice. The percentage of developmental B cell stages is shown relative to the total B220^+^ CD19^+^ BM. See Extended Data Fig. 1a for gating strategy. Stats: 1-tailed unpaired T-test. Other populations: NS. g, X chromosome usage (expressed allele frequency) was determined by allele-specific quantitative RT-PCR of B cell developmental stages in the bone marrow of individual heterozygous *Btk*^R28C/WT^ female mice. See Extended Data Fig. 1b for calibration of allele-specific quantitative qRT-PCR, Extended Data Fig. 1c for Sanger sequencing results. h, X chromosome usage as in f) in lymph node B cells of individual heterozygous *Btk*^R28C/WT^ female mice. See Extended Data Fig. 1c for Sanger sequencing. T cells do not express *Btk*. See Extended Data Figure 1d for quantification of X chromosome usage by an X-linked *Atrx^Luc/βGal^* reporter allele. i, Schematic of B cell progenitor cell proportions expressing *Btk*^WT^ or *Btk*^R28C^ alleles in the bone marrow of heterozygous *Btk*^R28C/WT^ female mice.

While a subset of disease-associated X-linked mutations confer a selective advantage to cells that express them and drive the preferential activation, expansion, or survival of variant-expressing over wild-type-expressing cells^22–24^ the great majority of disease-associated X-linked mutations do not confer a cell-autonomous selective advantage^2,9,25^. Hence, the preferential use of the X chromosome that harbours a disease mutation in heterozygous female patients with clinical disease remains largely unexplained, and has been ascribed to chance, fate, or bad luck^2,9,26^. Here, we explore the role of cell competition in preferential X chromosome usage. Cell competition is a pervasive force in human development, homeostasis, and disease^27–32^. Competition occurs when neighbouring cells have subtly different fitness levels, and results in the preferential contribution of ‘winner’ over ‘loser’ cells to specific cell types and tissues^27–32^. We find that competitive interactions can determine the impact of X-linked disease alleles by profoundly altering X chromosome usage. Interestingly, variants that drive competition and disease alleles interact genetically, even if they belong to completely different biochemical pathways and may not even be co-expressed in the same cells. These findings offer a potential explanation for the variable expressivity of X-linked traits in female individuals, and may be important for the diagnosis, treatment, and prevention of X-linked diseases.

### B-cell deficiency in female carriers of a *Btk* disease allele in a mouse model of XLA

The X-linked Burton’s tyrosine kinase gene *BTK* is required for B cell differentiation, survival and function^33,34^. Mutations in the human *BTK* gene selectively impair B- but not T-cell development and cause X-linked agammaglobulinaemia (XLA) with recurrent severe bacterial infections in males^35,36^. Heterozygous females are mostly asymptomatic, but rare individuals develop XLA, usually linked to preferential usage of the X chromosome harbouring the *BTK*^Mut^ disease allele^37–39^.

Mouse models of XLA recapitulate selective B cell deficiency in males^33,34,40^ due to a block in B cell development^33,34,41^. We began by characterising female carriers of the pathogenic *Btk*^R28C^ missense variant^42^ in a mouse model of XLA (Fig.1c, Extended Data Fig. 1a). We found that *Btk*^R28C/WT^ heterozygous females had a mild (∼30-50%) reduction in mature B cell numbers (Fig.1d). This phenotype was lineage-specific and affected B- but not T cells (Fig.1d), consistent with the requirement for BTK in B- but not in T cells^33,34,41,42^ (Fig.1e).

To understand the reduced B cell numbers in *Btk*^R28C/WT^ heterozygous females, we focused on B cell progenitor differentiation in the bone marrow (Fig.1e). *Btk*^R28C/WT^ heterozygous females had comparable frequencies of pro-, pre- and immature B cells to *Btk*^WT/WT^ controls, but the proportion of mature bone marrow B cells was reduced in *Btk*^R28C/WT^ heterozygous females compared to *Btk*^WT/WT^ controls (Fig. 1f). As most X-linked genes, *Btk* undergoes XCI, and therefore each *Btk*^R28C/WT^ cell expresses either *Btk*^R28C^ or *Btk*^WT^ but not both^37–39^. To determine the proportion of cells that express *Btk*^R28C^ versus *Btk*^WT^ we used allele-specific qRT-PCR, which detects *Btk*^R28C^ and *Btk*^WT^ transcripts with comparable efficiency (Extended Data Fig. 1b). We isolated pro-B, pre-B, immature B and mature B cell populations from the bone marrow of individual *Btk*^R28C/WT^ heterozygous females and applied allele-specific qRT-PCR to distinguish between *Btk*^R28C^ and *Btk*^WT^. This revealed that approximately 30% of early (pro- and pre-B, Fig. 1g) and intermediate (immature B, Fig. 1g) *Btk*^R28C/WT^ heterozygous B cell progenitors expressed *Btk*^R28C^. As expected, few mature B cells expressed *Btk*^R28C^, either in the bone marrow (Fig. 1g) or in peripheral lymphoid organs (Fig. 1h; Extended Data Fig. 1c, d). B cell development occurs in specific bone marrow niches that provide essential cellular interactions and soluble survival factors, and the availability of these niches is rate-limiting for mature B cell production^43–47^. In *Btk*^R28C/WT^ heterozygous females, the ∼30% of B cell progenitors that express the *Btk*^R28C^ disease allele (Fig. 1g) ultimately fail to contribute to the generation of mature B cells (Fig. 1f, h). Occupancy of rate-limiting niches by *Btk*^R28C^ progenitors therefore restricts the availability of niches for *Btk*^WT^ progenitors (Fig. 1i) and reduces the number of mature B cell in heterozygous females (Fig. 1d). Hence, mature B cell generation is affected in *Btk*^R28C/WT^ heterozygous females, even though - or perhaps more accurately because - the disease allele is not detectably expressed in mature B cells. We conclude that female carriers display mild B cell deficiency in a mouse model of XLA.

### Competition alters the phenotypic manifestation of *Btk*^R28C^ in heterozygous females

To address the impact of cell competition on the expressivity of X-linked traits we turned to our previous finding that missense variants of the X-linked *Stag2* gene trigger competition and reduce the contribution of variant-expressing cells to the lymphoid compartment in heterozygous females, both in human and in mouse^48^. STAG2 is a subunit of the cohesin complex, and the variants R370P, R370Q and W334A disrupt interactions with CTCF and other cohesin-interacting proteins^48,49^. Due to partial redundancy with STAG1, cells expressing variant STAG2 (*Stag2*^Var^ cells) form normal numbers of lymphocytes in the absence of *Stag2*^WT^ cells (i.e. in homozygous *Stag2*^Var/Var^ females and *Stag2*^Var^ hemizygous males) but fail to form B- or T cells when they are in direct competition with *Stag2*^WT^ cells in *Stag2*^WT/Var^ females^48^. Based on these findings we asked whether the presence of a *Stag2*^Var^ competition driver allele would be sufficient to alter the phenotypic impact of *Btk*^R28C^ heterozygosity. To this end we introduced a *Stag2*^R370Q^ competition driver allele on the X chromosome opposite to the one harbouring the *Btk*^R28C^ disease mutation (Fig. 2a).

**Figure 2.**
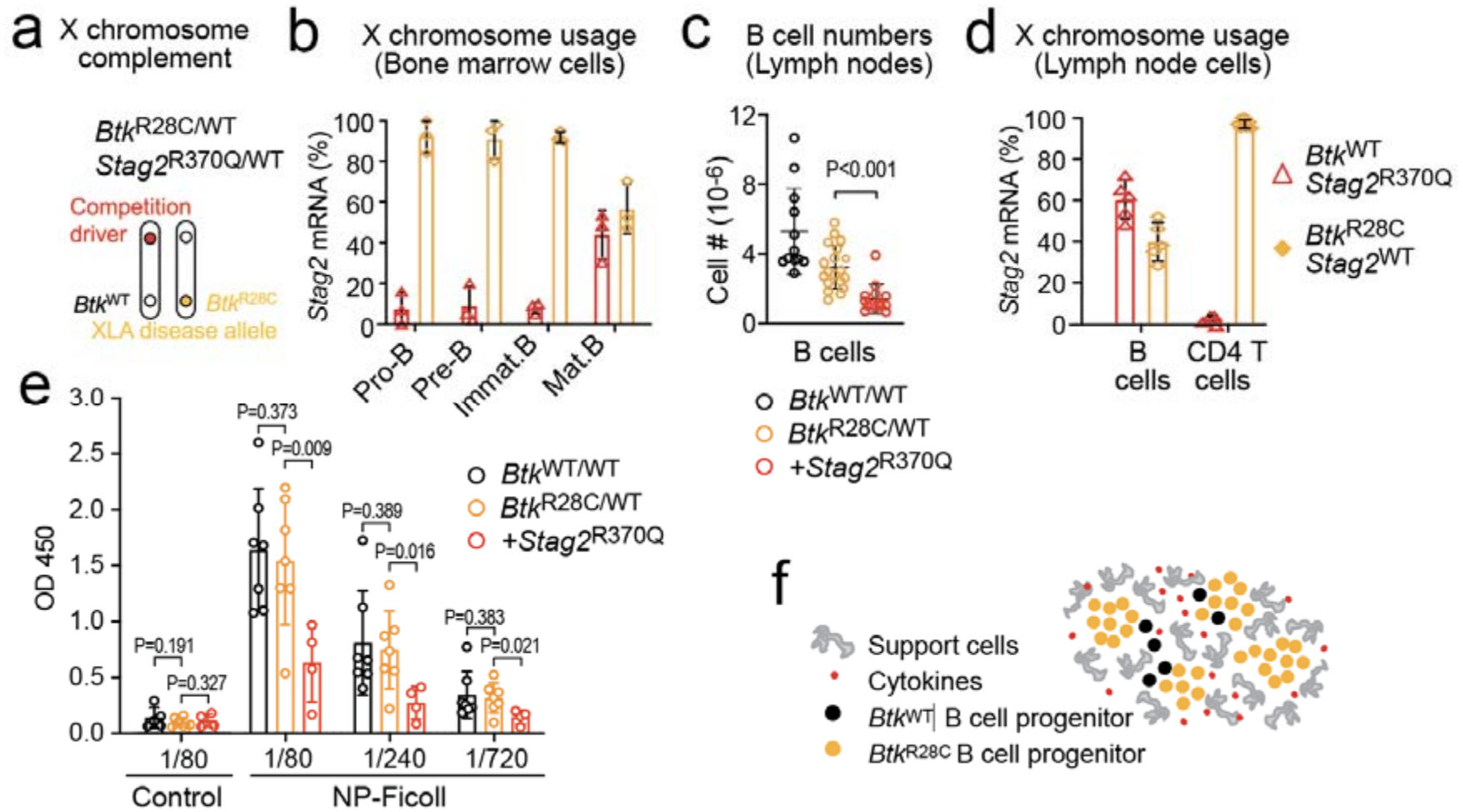
Competition alters the phenotypic manifestation of a heterozygous disease mutation in a mouse model of XLA. a, X chromosome complement of individual heterozygous *Btk*^R28C/WT^ female mice with a *Stag2*^R370Q^ competition driver allele positioned on the X chromosome opposite to the X that carries the *Btk*^R28C^ disease allele (X *Btk*^WT^ *Stag2*^R370Q^ X *Btk*^R28C^ *Stag2*^WT^). b, X chromosome usage (expressed allele frequency) as determined by allele-specific quantitative RT-PCR of B cell developmental stages in the bone marrow of individual female mice described in a. Compare with heterozygous *Btk*^R28C/WT^ in Fig. 1g. c, Mature B cell numbers recovered from superficial lymph nodes of individual *Btk*^WT^ *Stag2*^R370Q^ x *Btk*^R28C^ *Stag2*^WT^ heterozygous female mice described in a (red). B cell numbers for wild-type (black) and heterozygous *Btk*^R28C/WT^ female mice (yellow) are shown for comparison. Note that heterozygous *Btk*^WT/R28C^ female mice with a competition driver *in trans* show a further reduction in the number of LN B cells compared to *Btk*^WT/R28C^ female mice. Stats: LN B cells *Btk*^WT/R28C^ *Stag2*^R370Q^ vs *Btk*^WT/R28C^: 1-tailed unpaired T-test. d, X chromosome usage by mature B and CD4 T cells in the lymph nodes of individual *Btk*^WT^ *Stag2*^R370Q^ x *Btk*^R28C^ *Stag2*^WT^ female mice described in a was determined by allele-specific quantitative RT-PCR. e, NP-specific IgM/IgG antibody titres as determined by ELISA pre-bleed (left) and 1 week after NP-Ficoll immunisation (right) in the sera of individual mice of the indicated genotypes. See Extended Data Fig. 2b for a representation of these data as area under the curve (AUC). f, Schematic illustration of how the presence of a competition driver variant *in trans* aggravates the phenotype of *Btk*^R28C/WT^ heterozygous female mice: in this setting, the great majority of B cell progenitors express the *Btk*^R28C^ disease allele.

Analysis of B cell progenitor populations isolated from the resulting mice by *Btk*^R28C/WT^ allele-specific qRT-PCR showed that the competition effectively enforced the expression of the *Btk*^R28C^ disease mutation by the great majority of pro-, pre-, and immature B cells (Fig. 2b). The proportion of pro-, pre-, and immature B-cells expressing *Btk*^R28C^ increased from ∼30% in *Btk*^R28C/WT^ mice (Fig. 1g, above) to ∼90% in *Btk*^R28C/WT^ mice with *Stag2*^R370Q^ on the opposite X chromosome (Fig. 2b). As a result, *Btk*^R28C^ *Stag2*^R370Q^ compound heterozygote females (Fig. 2c red) generated fewer mature B cells in the BM (Extended Data Fig. 2a) and reduced numbers of mature lymph node B cells not just compared to wild-type mice (Fig. 2c, black) but also compared to *Btk*^R28C/WT^ heterozygous females in the absence of the competition driver (Fig. 2c, orange). Hence, the presence of a competition driver variant *in trans* aggravated the phenotype of female *Btk*^R28C^ carriers. Functionally, B cell responses to NP-Ficoll immunisation were reduced in *Btk*^R28C/WT^ heterozygous female mice that carry a competition driver variant *in trans* to the *Btk*^R28C^ disease allele (Fig. 2e).

We conclude that genetic interactions with a X-linked competition driver (*Stag2*^variant^) can alter the phenotypic manifestation of the X-linked *Btk*^R28C^ disease allele in compound heterozygous females by driving the near-exclusive use of the *Btk*^R28C^ disease allele in B cell progenitors, thus further reducing the generation of mature B cells (Fig. 2f).

### Chromosomal positioning of genetically interacting X-linked variants in *cis* versus *in trans* defines their impact on X chromosome usage and trait manifestation

We wondered whether the same competition driver variant that aggravates X-linked trait manifestation when positioned in trans to the *Btk*^R28C^ disease mutation would be able to alleviate the phenotypic manifestation of *Btk*^R28C^. To test this, we positioned the *Stag2*^R370Q^ competition-driver allele *in cis*, on the same X chromosome as *Btk*^R28C^ (Fig. 3a). In this setting, competition enforced the preferential, near-exclusive use of the X chromosome harbouring the *Btk*^WT^ allele in B cell progenitors (Fig. 3b, c) and mature B cells (Fig. 3d). The *Btk*^R28C^ disease allele was no longer actively used, and the frequency and number of mature B cells in bone marrow, spleen and lymph nodes returned close to what was observed in wild-type controls (Fig. 3e; Extended Data Fig. 3c). Functionally, *Stag2*^R370Q^ placed *in cis* to *Btk*^R28C^ rescued the detrimental impact of *Stag2*^R370Q^ placed *in trans* on antibody responses to NP-Ficoll immunisation (Fig. 3f). Fig. 3g compares the proportion of B cell progenitors and mature B- and T cells that use the *Btk*^R28C^ versus *Btk*^WT^ alleles between *Stag2*^R370Q/WT^ *Btk*^R28C/WT^ compound heterozygous females where *Stag2*^R370Q^ and *Btk*^R28C^ were placed *in cis* (top) or *in trans* (bottom). Depending on the chromosomal position of the competition driver allele, the proportion of B cell progenitors that use the *Btk*^R28C^ disease allele differs from very few to the great majority (∼90%; Fig. 3g). Hence, competition can ameliorate as well as aggravate the expressivity of the X-linked *Btk*^R28C^ disease mutation in heterozygous females.

**Figure 3.**
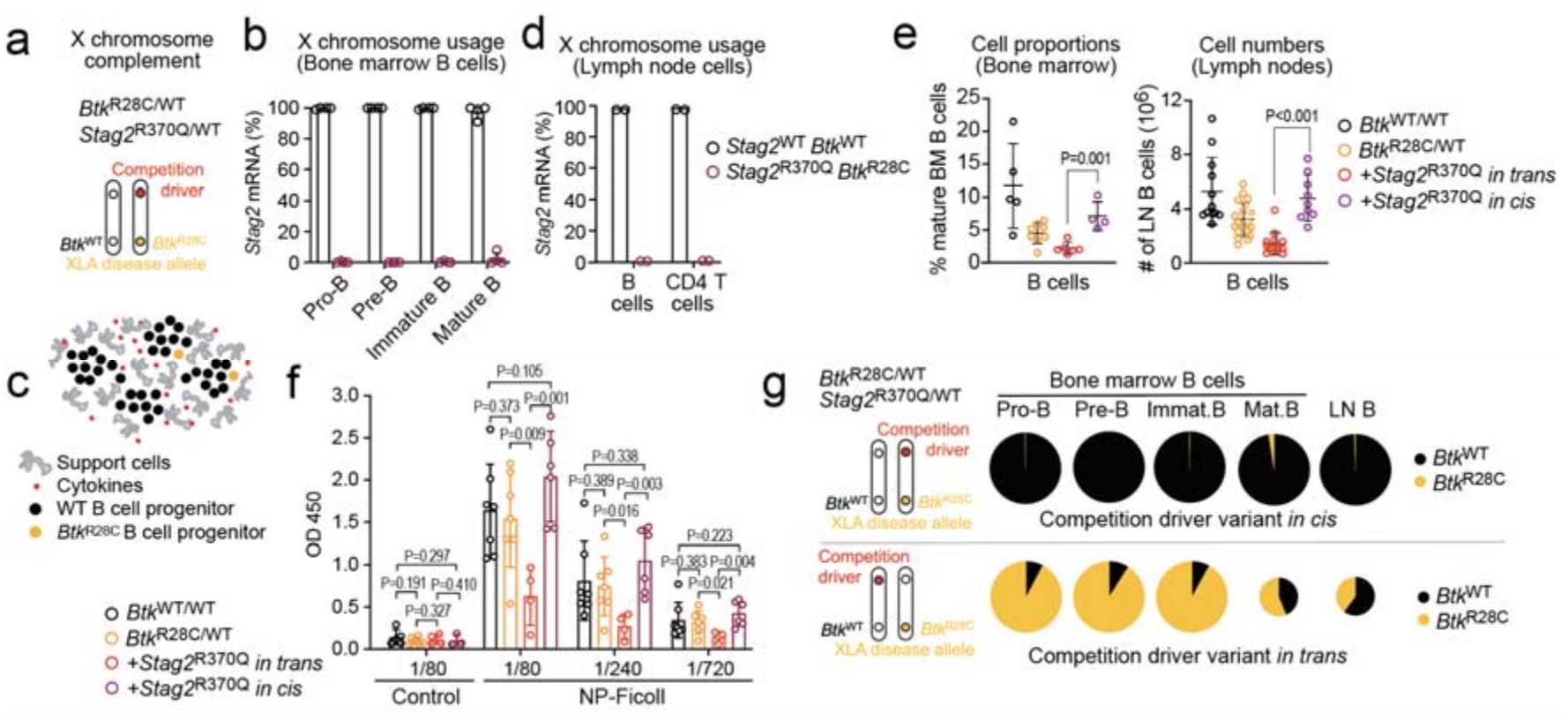
Chromosomal positioning in *cis* versus *trans* defines the impact of genetically interacting X-linked variants on X chromosome usage and X-linked trait manifestation. a, X chromosome complement of *Stag2*^R370Q/WT^ *Btk*^R28C/WT^ compound heterozygous females with *Stag2*^R370Q^ and *Btk*^R28C^ placed *in cis* (X *Btk*^WT^ *Stag2*^WT^ X *Btk*^R28C^ *Stag2*^R370Q^). b, X chromosome usage (expressed allele frequency) as determined by allele-specific quantitative RT-PCR of B cell developmental stages in the bone marrow of individual female mice described in a. Note the near-exclusive use of *Btk*^WT^ in this setting. c, Illustration how a competition driver variant *in cis* with *Btk*^R28C^ enforces the near-exclusive use of the *Btk*^WT^ allele by B cell progenitors d, Allele-specific quantitative RT-PCR of mature B and CD4 T cells in the lymph nodes of individual female X *Btk*^WT^ *Stag2*^WT^ X *Btk*^R28C^ *Stag2*^R370Q^ mice described in a. Note the near-exclusive use of the X chromosome harbouring *Btk*^WT^ in this setting. e, Proportions (left) and numbers (right) of mature B cells in the bone marrow (left) and in lymph nodes (right) of individual female mice with the indicated genotypes. Stats: 1-tailed unpaired T-test. f, NP-specific antibody titre by ELISA pre-bleed (left) and 1 week after NP-Ficoll immunisation (right) in the sera of individual mice of the indicated genotypes. See Extended Data Fig. 3d for a representation of these data as area under the curve (AUC). g, Summary of *Btk*^R28C^ (yellow) versus *Btk*^WT^ (black) allele usage in B cell progenitors and mature B- and T cells in *Stag2*^R370Q/WT^ *Btk*^R28C/WT^ compound heterozygous females with *Stag2*^R370Q^ and *Btk*^R28C^ placed in cis (Fig. 3b, d) or in trans (Fig. 2b, d). Reduced size pie plots indicate reduced B cell numbers.

### Competition determines the phenotypic manifestation of a heterozygous disease mutation in a mouse model of Lesch-Nyhan disease

Next, to ask whether the impact of competition on X chromosome usage and the expressivity of X-linked disease mutations was confined to the XLA model or more widely applicable, we examined HPRT deficiency. HPRT is a metabolic enzyme, and therefore mechanistically distinct from both the tyrosine kinase BTK and the cohesin subunit STAG2. Hemizygous *HPRT* mutant XY males develop Lesch-Nyhan disease, while most, but not all, *HPRT*^WT/Mut^ females remain asymptomatic. The majority of the few *HPRT*^WT/Mut^ females who develop Lesch-Nyhan disease show strongly skewed X chromosome usage towards the disease allele^14–20^. Previous work had established that HPRT-deficiency confers a selective disadvantage to progenitor cells^25^, and skewing in favour of *HPRT*^Mut^ cells is therefore unlikely to occur by chance. An alternative explanation for skewing in favour of *HPRT*^Mut^ cells is the presence of deleterious mutations on the X chromosome harbouring wild-type *HPRT1* that would preclude the use of that X chromosome, but such mutations have not been found in the majority of patients^17^. Hence, the determinants of skewed X chromosome usage in female patients with Lesch-Nyhan disease remain to be established.

We therefore tested the potential impact of cell competition on X chromosome usage in a mouse model of Lesch-Nyhan disease^50^ (Fig. 4a). Since the *Hprt*^Mut^ transcript contains a frameshift that could destabilise mRNA we supplemented allele-specific quantitative RT-PCR by a previously described X-linked *Atrx^Luc/βGal^* reporter allele^48^. The enzymatic activity of βGal converts non-fluorescent Fluorescein-di-beta-D-galactopyranoside (FDG) into green fluorescent FITC, which allows the identification of *Hprt*^Mut^ cells by flow cytometry. In the absence of a competition driver variant, cells expressing *Hprt*^WT^ were more frequent than *Hprt*^Mut^ cells in the haematopoietic stem cell compartment (Fig. 4b), in lymphocyte progenitors (Fig. 4c) and in mature lymphocytes (Fig. 4d). Remarkably, the introduction of a competition driver variant *in trans* (Fig. 4e) reversed the dominance of *Hprt*^WT^ cells and instead resulted in a near-complete skewing in favour of *Hprt*^Mut^ cells in lymphoid progenitors and the mature lymphocyte compartment (Fig. 4f-h, Extended Data Fig. 4b). This finding unambiguously demonstrates that competition can alter the phenotypic manifestation not only of *Btk*^R28C^ but also of *Hprt*^Mut^ disease alleles in heterozygous females by changing X chromosome usage.

**Figure 4.**
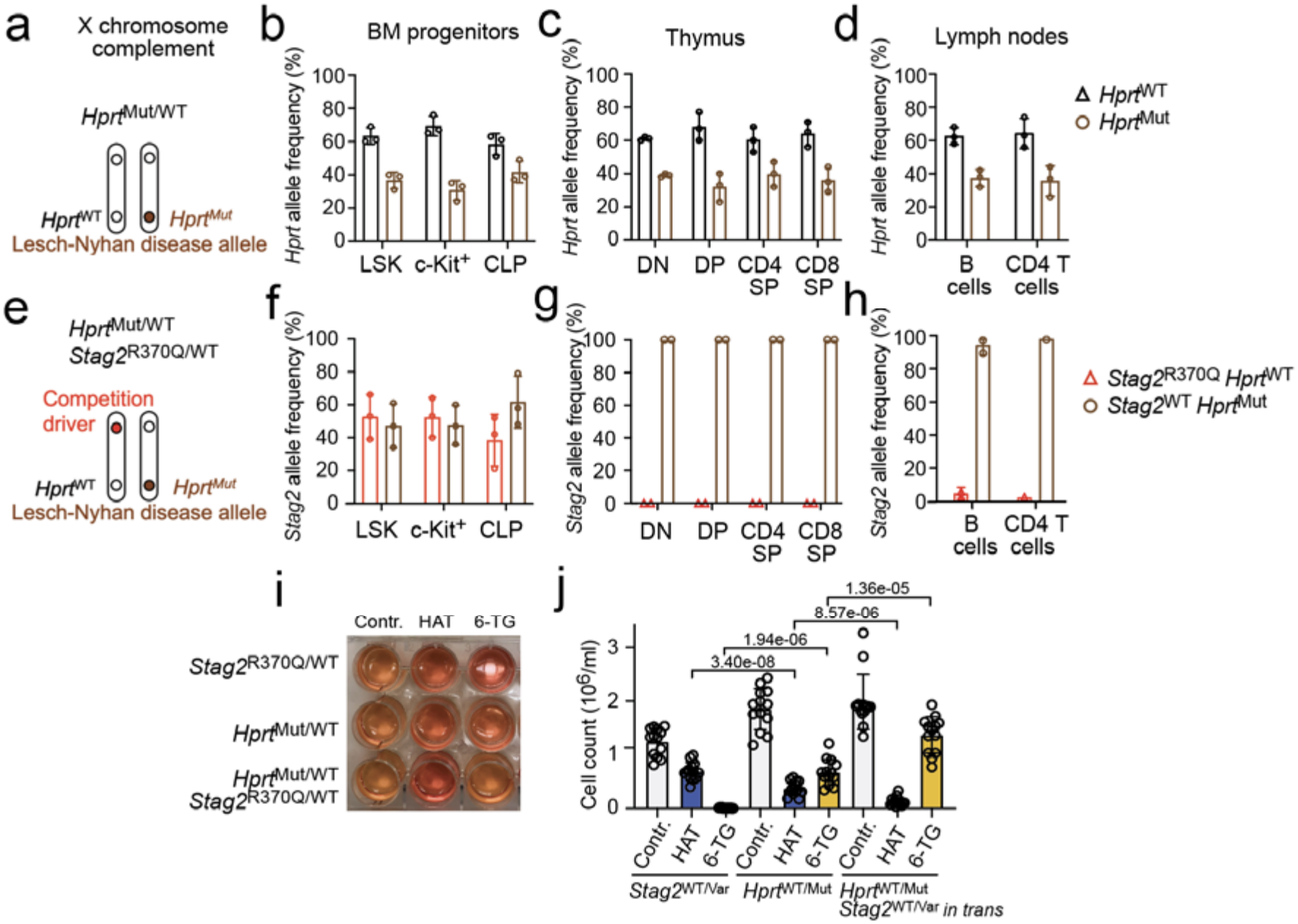
Competition determines X chromosome usage and the phenotypic manifestation of HPRT deficiency. a, X chromosome complement of heterozygous *Hprt*^WT/Mut^ female mice b-d, X chromosome usage (expressed allele frequency) was determined in individual female mice by expression of an *Atrx^Luc/βGa^* reporter by flow cytometry in BM progenitors (b), developing thymocytes (c) and mature lymph node cells (d). The assay is based on the conversion of non-fluorescent fluorescein-di-beta-D-galactopyranoside (FDG) into green fluorescent FITC by the enzymatic activity of βGal (Ref.^48^). e, X chromosome complement of heterozygous *Hprt*^WT/Mut^ *Stag*^2R370Q/WT^ female mice f-h, X chromosome usage (expressed allele frequency) as determined by allele-specific quantitative RT-PCR in BM progenitors (f), developing thymocytes (g) and mature lymph node cells (h) of individual female mice. Results were confirmed by *Atrx^Luc/βGa^* reporter as described in b-d (see Extended Data Fig. 4b). i,j, X-linked competition alters resistance of bone marrow pre-B cells to 6-TG, a phenotypic trait associated with HPRT deficiency^25^. Image of tissue culture plate with genotypes and culture conditions (i). Summary of cell counts (10^6^/ml). Two experiments with 13 technical replicates per genotype and condition. Mean ± SD, statistical significance was determined by two-tailed T test after normalising to the mean cell number for each genotype in control media (see Extended Data Fig. 4d). HAT: hypoxanthine aminopterin thymidine.

*Hprt*^Mut^ mouse models do not recapitulate the neurological features of Lesch-Nyhan disease but share key biochemical features of HPRT deficiency^50^. Notably, HPRT-deficient cells lack the salvage pathway for purine biosynthesis and are therefore susceptible to aminopterin, a drug that inhibits dihydrofolate reductase and blocks de novo purine synthesis. Conversely, HPRT converts 6-thioguanine (6-TG) into a toxic thio-monophosphate, and HPRT-deficient cells are therefore resistant to 6TG (Ref.^25^). We therefore asked whether skewed X chromosome use enforced by competition was sufficient to alter the functional phenotype of HPRT deficiency. We isolated pre-B cells from the bone marrow of control and *Hprt*^WT/Mut^ heterozygous female mice and compared their sensitivity to 6-TG in the absence and the presence of a competition driver allele *in trans* (Extended Data Fig. 4a). After 4 days of exposure, inspection of tissue culture wells suggested that *Hprt*^WT/Mut^ heterozygous female pre-B cells with a competition driver *in trans* were more highly resistant to 6-TG (note that acidification of the media was comparable to control media) than *Hprt*^WT/Mut^ heterozygous female pre-B cells without a competition driver (Fig. 4i). Cell counts and statistical analysis confirmed that the presence of a competition driver *in trans* significantly increased the 6-TG resistance of *Hprt*^WT/Mut^ heterozygous pre-B cells (Fig. 4j and Extended Data Fig. 4c, d). Aminopterin can slow the growth and alter the metabolism even of HPRT-sufficient cells^51^ (Fig. 4i). Nevertheless, the HAT resistance of *Hprt*^WT/Mut^ heterozygous female pre-B cells was significantly reduced when X chromosome usage was biased in favour of the *Hprt*^Mut^ allele by a competition driver *in trans* (Fig. 4j).

Together with the *Btk* data, these findings demonstrate that cell competition can control the expressivity of X-linked disease mutations by altering X chromosome usage in mouse models of human disease.

### X-linked competition controls the expressivity of a ‘dominant’ disease allele in a mouse model of SLE

X-linked disease alleles that confer a selective advantage to cells that express them display an aggressive phenotype in heterozygous females. This dominant behaviour is illustrated by a gain of function variant in the immune sensor Toll-like receptor 7 (*TLR7*)^24^. *TLR7*^Y264H/WT^ heterozygous female patients present with systemic lupus erythematosus (SLE) with increased B cell activation, expansion and survival, which leads to increased B cell numbers and the production of anti-nuclear antibodies^24^. This phenotype is replicated in a *Tlr7*^Y264H/WT^ mouse model^24^ (Fig 5a) with increased B cell numbers (Fig 5b), a decrease in the ratio of T cell to B cells (Fig 5c) and the production of anti-nuclear antibodies (Fig 5d) in *Tlr7*^Y264H/WT^ heterozygous female mice. We compared 10-12 week old *Tlr7*^Y264H/WT^ heterozygous female mice and *Tlr7*^Y264H/WT^ heterozygous female mice with a competition driver allele positioned *in cis*, on the same X chromosome as the *Tlr7*^Y264H^ disease allele (Fig 5a). The presence of the competition driver allele ameliorated B cell cellularity (Fig 5b), normalised T/B cell ratios (Fig 5c), and reduced anti-nuclear antibodies (Fig 5d) in *Tlr7*^Y264H/WT^ heterozygous female mice (Fig 5a-d), indicating that X-linked competition can control the detrimental impact of the *Tlr7*^Y264H^ disease mutation. Together, the *Btk*, *Hprt* and *Tlr7* data firmly establish that competition can alter the expressivity of X-linked disease mutations in female individuals by changing X chromosome usage.

**Figure 5.**
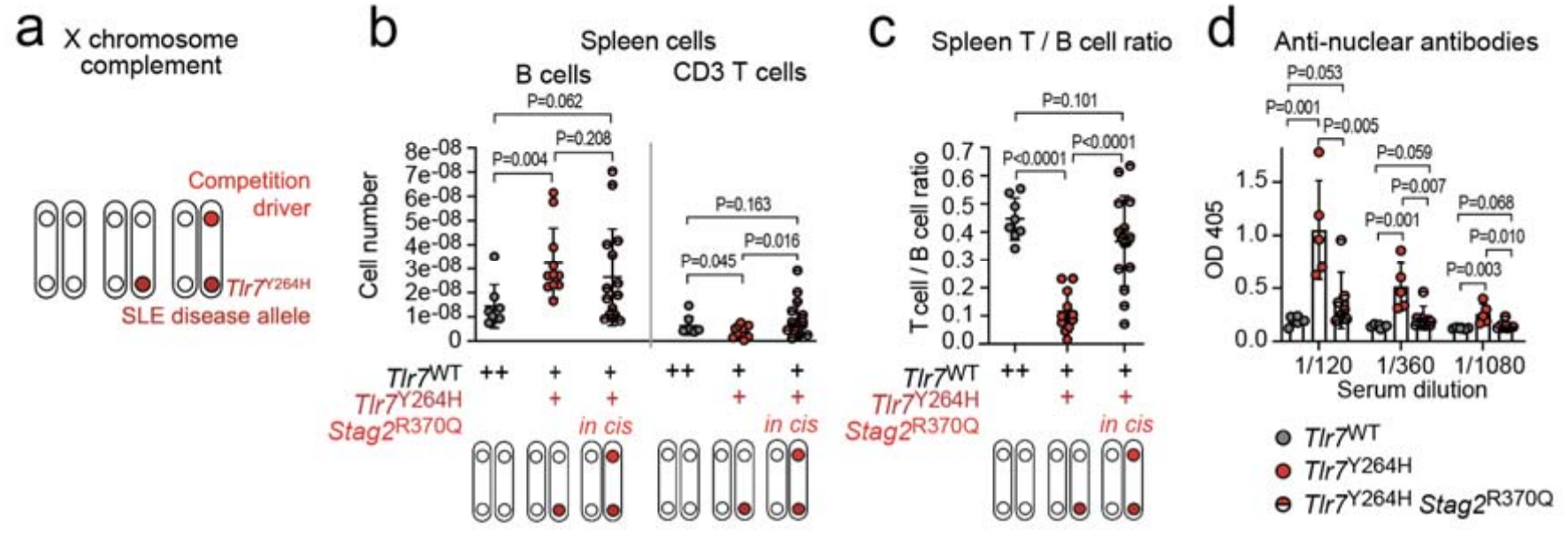
X-linked competition controls the impact of an activating *Tlr7* mutation. a, Chromosome complement of *Tlr7*^WT/WT^, *Tlr7*^Y264H/WT^ heterozygous, and *Tlr7*^Y264H/WT^ heterozygous female mice with a competition driver allele positioned in cis, on the same X chromosome as the *Tlr7*^Y264H^ disease allele b, Numbers of splenic B- and T cells of individual 10-12 week old control (left) *Tlr7*^Y264H/WT^ heterozygous (middle), and *Tlr7*^Y264H/WT^ heterozygous female mice with a competition driver allele positioned in cis (right). Stats: 1-tailed unpaired T-test. c, Ratio of T- to B cells in spleen of individual 10-12 week old control (left) *Tlr7*^Y264H/WT^ heterozygous (middle), and *Tlr7*^Y264H/WT^ heterozygous female mice with a competition driver allele positioned in cis (right). Stats: 1-tailed unpaired T-test. d, Anti-nuclear antibodies were quantified by serial serum dilution and ELISA. Data for individual 10-12 week old female mice of the indicated genotypes are shown.

## Discussion

The phenotypic manifestation of X-linked disease in female individuals shows tremendous, and largely unexplained, variability^2–4^. A potential cause of this variability, explored herein, is that competition alters the proportion of cells that express X-linked disease mutations. Competitive X chromosome skewing might determine whether or not X-linked traits manifest in female carriers of X-linked disease alleles.

In a mouse model of XLA, *Btk*^R28C/WT^ heterozygous females express the mutant allele in ∼30% of B cell progenitors, accompanied by a mild reduction in B cell numbers. The presence of a competition driver variant on the X chromosome opposite *Btk*^R28C^ resulted in a pronounced increase in the proportion of B cell progenitors that express the disease allele. As a result, mature B cell numbers were drastically reduced, and T cell-independent B cell responses were diminished when mice were subsequently immunized with the model antigen DNP-Ficoll. Hence, X-linked competition can indeed aggravate an X-linked disease phenotype by enforcing the preferential use of a disease mutation in heterozygous females.

We confirmed that competition can profoundly alter the usage of an X chromosome harbouring a disease mutation in heterozygous females in a mouse model of HPRT deficiency. *HPRT1* mutations are of particular interest because of the extreme inter-individual variability in the manifestation of heterozygous mutations XX human individuals. While most *HPRT1* heterozygous females remain asymptomatic, a small number manifest Lesch-Nyhan disease with similar severity to hemizygous males^14–20^. Consistent with a role for X chromosome usage in the phenotypic manifestation of *HPRT1* mutations, females with Lesch-Nyhan disease show extreme X chromosome skew in favour of *HPRT1*^Mut^ (Ref.^14–20^). However, the forces underlying this skew have remained obscure. Skewing towards *HPRT1*^Mut^ is unlikely due to chance alone, since *HPRT1*^Mut^-expressing progenitor cells are selected against^25^. We therefore asked whether competition can skew X chromosome usage in a mouse model of Lesch-Nyhan disease. Indeed, a competition driver allele positioned *in trans* was sufficient to counteract the selective advantage of *Hprt*^WT^-expressing cells in heterozygous female mice. In lymphocytes, the resulting HPRT deficiency manifests as resistance to 6-TG. The near-exclusive usage of the mutant allele enforced by competition is significant because it mirrors the X chromosome skew in favour of *HPRT1*^Mut^ observed in *HPRT1* heterozygous female patients with Lesch-Nyhan disease^14–20^. We propose X-linked competition driver variants as a plausible mechanism underlying skewed X chromosome usage and the expressivity of X-linked disease mutations in heterozygous XX individuals.

Conversely, the presence of a competition driver variant *in cis* (on the same X chromosome) can ameliorate the manifestation of disease mutations. In the XLA model, the proportion of B cell progenitors expressing the *Btk*^R28C^ disease mutation fell from ∼90% with a competition driver *in trans* to <5% when the same competition driver was positioned *in cis*. Hence, the same variant can drive the proportion of disease allele-expressing cells in opposite directions, depending on chromosomal position. In a mouse model for SLE based on a human *TLR7*^Y264H^ gain of function mutation^24^, placing a competition driver variant on the same X chromosome as the disease allele also ameliorated disease manifestation.

There is a growing realisation that cell competition involves mutual interactions between metabolic states, ribosomal protein synthesis, proteotoxic stress, and p53 activation^32^. Intriguingly, several familiar and widely prescribed drugs reportedly activate or abrogate cell competition. For example, metformin reduces the competitive advantage of HSCs with oncogenic *Dnmt3a*^R878H^ mutations^52,53^ and abrogates oncogene-driven epithelial cell competition^54^, statins block cell competition by inhibiting HMG Co-A and the mevalonate pathway, which controls cell competition through Hippo-YAP/TAZ (Ref.^55^), and inhibiting translation by rapamycin can prevent proteotoxic stress, a driver of cell competition^56–58^. Hence, competition is at least to a degree potentially reversible.

Of note, the tyrosine kinase BTK, the metabolic enzyme HPRT and the immune sensor TLR7 are functionally unrelated and not known to act in the same biochemical pathways as the cohesin subunit STAG2. Thus, variants that drive competition do not need to act in disease-related pathways in order to alter the expressivity of X-linked disease mutations. Genetic interactions that result in competitive X chromosome skew occur not within or between chromosomes as do conventional *cis* or *trans* effects but rather between cells. In apparent contrast to ‘cyto-trans’ effects where genetic variants expressed in one immune cell type influence the abundance of another immune cell type^59^, the cellular interactions that drive competitive X chromosome skew do not necessarily involve receptor-ligand pairs across different cell types. To enable therapeutic, or even preventative, treatments for X-linked disease driven by competition in heterozygous females it will be important to clarify the developmental timing, cell type specificity and molecular mechanisms by which competition driver variants modify X chromosome usage.

## Acknowledgements

We thank Carola Vinuesa (Crick), Jasper Visser and Shannon Kolk (Radboud University, Nijmegen, The Netherlands) for mice, Zoe Webster and her team for rederivations, James Elliott and Bhavik Patel for cell sorting, Julia Merkenschlager and Ronak Patel (Harvard Medical School) for advice and reagents for immunisations and ELISAs, James Ware, James Turner (Crick), Sing Sing Way (Cincinnati Children’s Hospital), Hyder Jinnah (Emory University) and Julia Merkenschlager (Harvard Medical School) for discussion. Supported by the Medical Research Council, UK (MM), Wellcome Investigator Award 099276/Z/12/Z (MM) and Wellcome Discovery Award 339459/Z/25/Z (MM).

## Methods

### Mice

Mouse work was done under a UK Home Office project licence and according to the Animals (Scientific Procedures) Act. Mice carrying *Stag2* variants and the *Atrx^Luc/βGal^* reporter allele^48^, *Btk*^R28C^ (CBA/CaHN-Btk^xid^/J; Jax 001011; Ref.^42^), *Hprt*^Mut^ (B6.129P2-*Hprt1b-m3*/J; Ref.^50^) have been described. *Tlr7*^Y264H^ mice^24^ were the kind gift of Carola Vinuesa (Crick).

### Antibody staining, flow cytometry analysis and cell sorting

Mouse bone marrow cells were stained for lineage markers using biotinylated CD4, CD8, B220, CD19, NK1.1, CD11b, Ter119, and Gr-1 antibodies, incubated with streptavidin magnetic beads (Miltenyi 130-048-102), and depleted using MACS LS columns (Miltenyi Biotec 130-042-401). To analyse and sort LSKs, c-kit+ cells and CLPs, lineage-negative cells were stained with Sca-1-BV510 (BD 565507), cKit-PE-Cy7 (Thermo Fisher 25-1171-82), FLT3-PE (Thermo Fisher 12-1351-82), CD127 (Thermo Fisher 17-1271-82) and streptavidin-eFluor 450 (eBioscience 48-4317-82). To isolate B cell progenitors, bone marrow cells were depleted of Ter119, CD11b and Gr-1 and stained with B220-FITC (BD 553088), IgM-BV421 (BioLegend 406517) and CD43-APC (BD 560663) antibodies. Cells from the cervical, axillary and inguinal lymph nodes of each individual mouse were pooled, counted, and stained with B220-PE (BioLegend, 103240) or CD19-PE (BD 553786) and CD4-APC (invitrogen, 17-0441-81) antibodies. Splenocytes were depleted of Ter119 and stained with B220-FITC and CD3-PE-Cy7 (BioLegend, 100220) Cell populations were analysed using a BD Fortessa Flow Cytometer and sorted using a BD Aria Fusion or Aria III.

### NP-Ficoll immunization and antibody detection

After taking pre-immunisation blood samples, 6-8 week old mice were injected intraperitoneally with 50 ug of NP-Ficoll (DAG-WT3840 Creative Diagnostics) and post-immunisation blood samples were taken one week later. NP-specific serum antibodies were measured by ELISA. 96 well plates were coated overnight with 5ug/ml of NP(7)-BSA followed by five washes with PBS + 0.05% Tween-20. Plates were then blocked with 5% milk in PBS. All subsequent incubations were for 1 h 30 min at 22°C followed by five washes with PBS 0.05% Tween-20. Blocked plates were incubated with diluted serum samples and developed with HRP-conjugated anti-mouse IgG/M and TBM ELISA substrate solution (ab171522, Abcam). The reaction was stopped with ELISA Stop Solution (SS04, Invitrogen) and plates were read at 450nm using a FLUOstar Omega Plate Reader.

### Detection of anti-nuclear antibodies (ANAs)

Plates were coated with poly-L-lysine followed by addition of 2.5 µg of RNA overnight (AM7120G, Thermo Fisher Scientific). After 5 washes with PBS + 0.05% Tween-20, plates were blocked with 5% BSA in PBS. All subsequent incubations were for 1 h 30 min at RT followed by five washes with PBS + 0.05% Tween-20. Serum samples diluted in blocking buffer were added and plates were then developed with goat anti-mouse IgG-AP (1030-04, SouthernBiotech) and phosphatase substrate (Sigma-Aldrich, S0942). The reaction was stopped with 3M NaOH and plates were read at 405nm using a FLUOstar Omega Plate Reader.

### Live cell reporter assays

Thymocytes, lymphocytes, and bone marrow cells were isolated and bone marrow was depleted of cells expressing the lineage markers CD4, CD8, B220, CD19, NK1.1, CD11b, Ter119, GR-1 and β-galactosidase activity was determined as described^48^: 1mM of non-fluorescent fluorescein di-β-D-galactopyranoside (FDG, F1179 Thermo Fisher) substrate was delivered into the cells by hypotonic loading at 37^ο^C. 2 x 10^6^ - 2 x 10^7^ cells in 100 μl PBS, 2% FBS and 10 mM HEPES (Merck H0887) were prewarmed to 37^ο^C, and 100 μl of pre-warned FDG solution was added to 100 μl of cells for 1 min. To stop FDG loading, samples were placed on ice and 2ml of ice-cold PBS, 2% FBS and 10 mM HEPES was added. Following 45 min incubation on ice, cells were stained for surface markers as described above, and conversion of FDG into FITC was detected by flow cytometry. All experiments included cells lacking the *Atrx^Luc/βGal^* reporter as negative controls.

### Pre-B cell culture

Bone marrow B cell progenitors were sorted based on the expression of B220, CD19, IgM and CD43 and cultured in IMDM (Invitrogen) supplemented with 10% FCS (Clontech), 1% Penicillin-Streptomycin (Invitrogen) and 1% Ultraglutamin (Lonza) on mitomycin-C-treated OP-9 feeder cells in the presence of 5μg/ml recombinant IL-7 (PeproTech 217-17-10UG) and where indicated HAT Supplement (Cat #21060017 ThermoFisher, working concentration 0.1 mM sodium hypoxanthine, 0.4 μM aminopterin, 16 μM thymidine) or 6-TG (Cat # A4882 MERCK, 5 μg/mL). Cells were counted in a haemocytometer and analysed by flow cytometry 4-5 days later.

### RNA extraction, reverse transcription and allele-specific qPCR

RNA was extracted from sorted cells as described^48^ using the RNeasy Plus Micro Kit (Qiagen) according to the manufacturer’s instructions. cDNA was synthesized using SuperScript III reverse transcriptase (Thermo Fisher) following the manufacturer’s instructions, with 10uM random primers. Allele-specific qPCR assays were performed with TaqMan Fast Universal Master Mix (ThermoFisher) and run on a CFX96 Real-Time PCR machine (Bio-Rad). Allele-specific primers and fluorescent TaqMan probes were used to discriminate between wild-type and variant alleles. Percentages of wild-type and variant mRNA were calculated based on the normalized ΔC_T_ values between amplification with wild-type and variant TaqMan probes.

#### Primers

*Stag2* R370Q Fwd (5’-ATGTCTTACTGCTTTACAAGGGC-3’)

*Stag2* R370Q Rev (5’-TGCAGTTAGAACTTCTTCACTACTC-3’)

*Btk* R28C Fwd (5’-TCCCAGCAGAAAAAGAAAACATCA-3’)

*Btk* R28C Rev (5’-GCCTCTTCTCCCACGTTCAA-3’)

#### TaqMan probes

*Stag2* WT (HEX-TCTTTACCAGTCGATTCAAGGATA-BHQ)

*Stag2* R370Q (6-FAM-TCTTTACCAGTCAATTCAAGGATAG-BHQ)

*Btk* WT (Cy5-CTT CAA GAA GCG CCT GTT TCT-BHQ3)

*Btk* R28C (HEX-CTT CAA GAA GTG CCT GTT TCT-BHQ-1)

## Sanger sequencing

Genomic DNA was isolated from sorted cells using the DNeasy Blood&Tissue Kit (Qiagen), following the manufacturer’s instructions. Genomic DNA was amplified by PCR followed by Sanger Sequencing. *Stag2* allele-specific primers: R370Q Fwd 5’-TCTTACTGCTTTACAAGGGCTTT-3’, Rev 5’-AGATGGGACAAATGGATGGA-3’ as described^48^. cDNA was PCR-amplified for Sanger sequencing using the allele-specific primers Stag2 R370Q Fwd 5’-GCATTGAAGAGATTGGCATTTGG-3’, Rev 5’-AGAAATTCTCCAGCTGCAACT-3’.

## Data availability

Source data are provided with this paper.

## Code availability

No custom code was generated for this study.

---

**Extended Data Figure 1:**
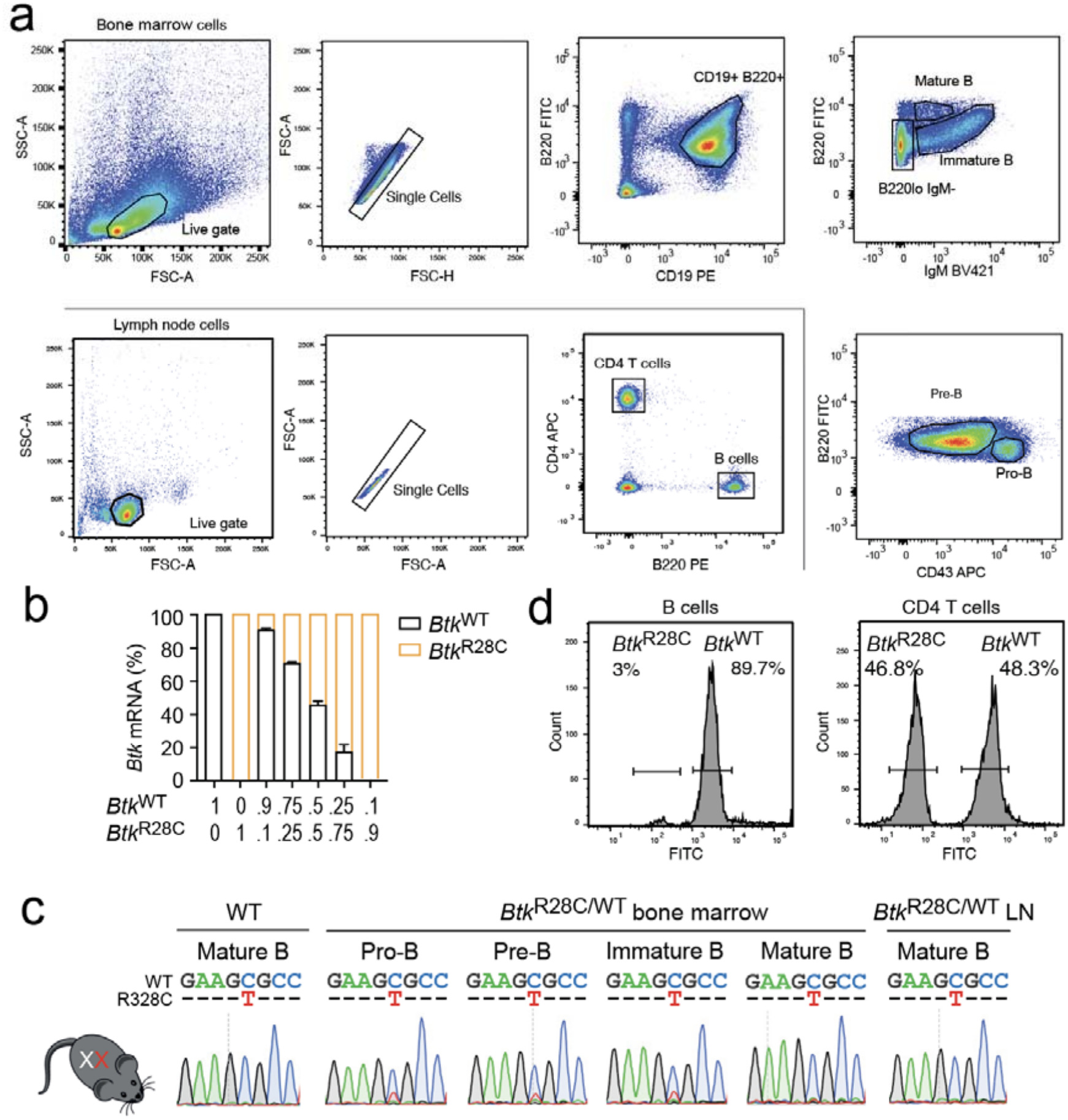
Assays for X chromosome usage - calibration and single cell *Atrx* reporter. a, Flow cytometry gating of cell populations described in Fig.1 b, qRT-PCR calibration of the allele-specific qRT-PCR assay c, Sanger sequencing confirmed presence of *Btk*^R28C^-expressing B cell progenitors and absence of *Btk*^R28C^-expressing mature B cells d) X chromosome usage by mature lymph node B- and CD4 T cells of heterozygous *Btk*^R28C/WT^ female mice as determined by an *Atrx^Luc/βGal^* reporter allele^48^ integrated in the *Btk*^WT^ X chromosome. Note that the X chromosome harbouring the *Btk* disease allele is used by only a small minority of B cells. By contrast, T cells, which do not rely on BTK, use both X chromosomes roughly equally

**Extended Data Figure 2.**
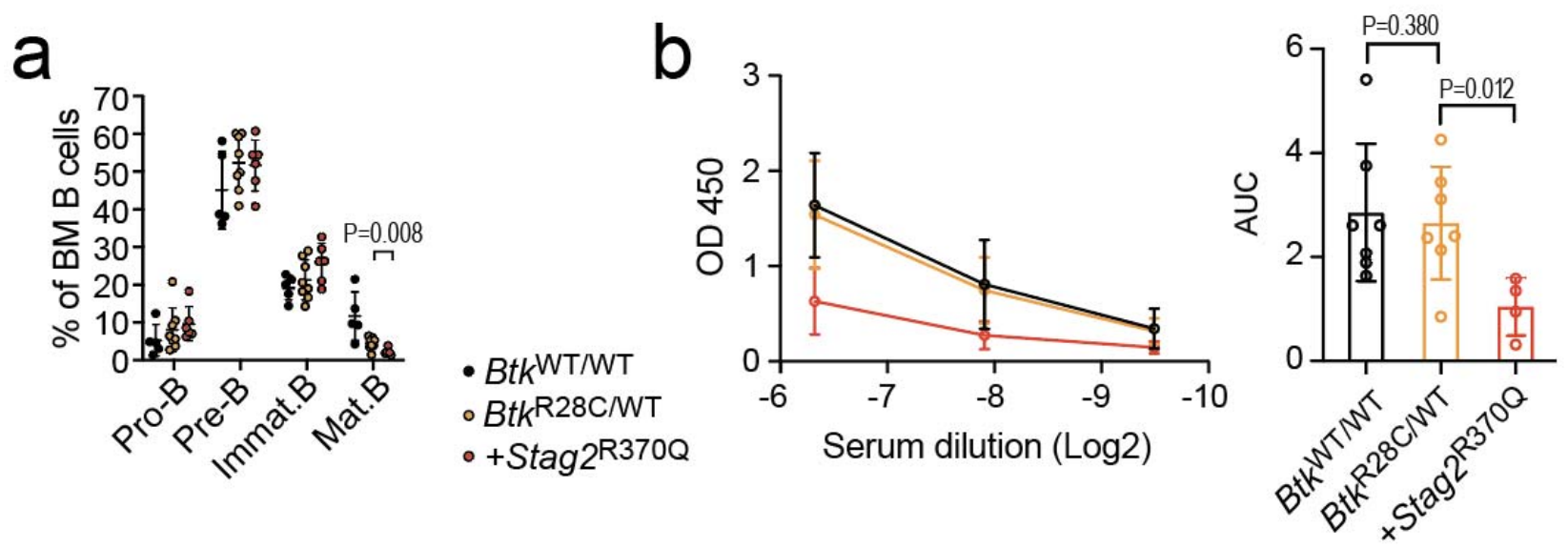
The impact of competition on B cell maturation in the BM of *Btk*^WT/R28C^ female mice and the ability to mount a T cell-independent antibody response. a, The abundance of each developmental B cell stage is shown as the percentage of B220^+^ CD19^+^ BM B cells in the bone marrow of individual mice withthe indicated genotypes. Note that heterozygous *Btk*^WT/R28C^ females with a competition driver *in trans* show a further reduction in mature bone marrow B cells compared to *Btk*^WT/R28C^ females. Stats: 1-tailed unpaired T-test b, NP-specific IgM/IgG antibody titres from Fig. 2e represented as AUC.

**Extended Data Figure 3:**
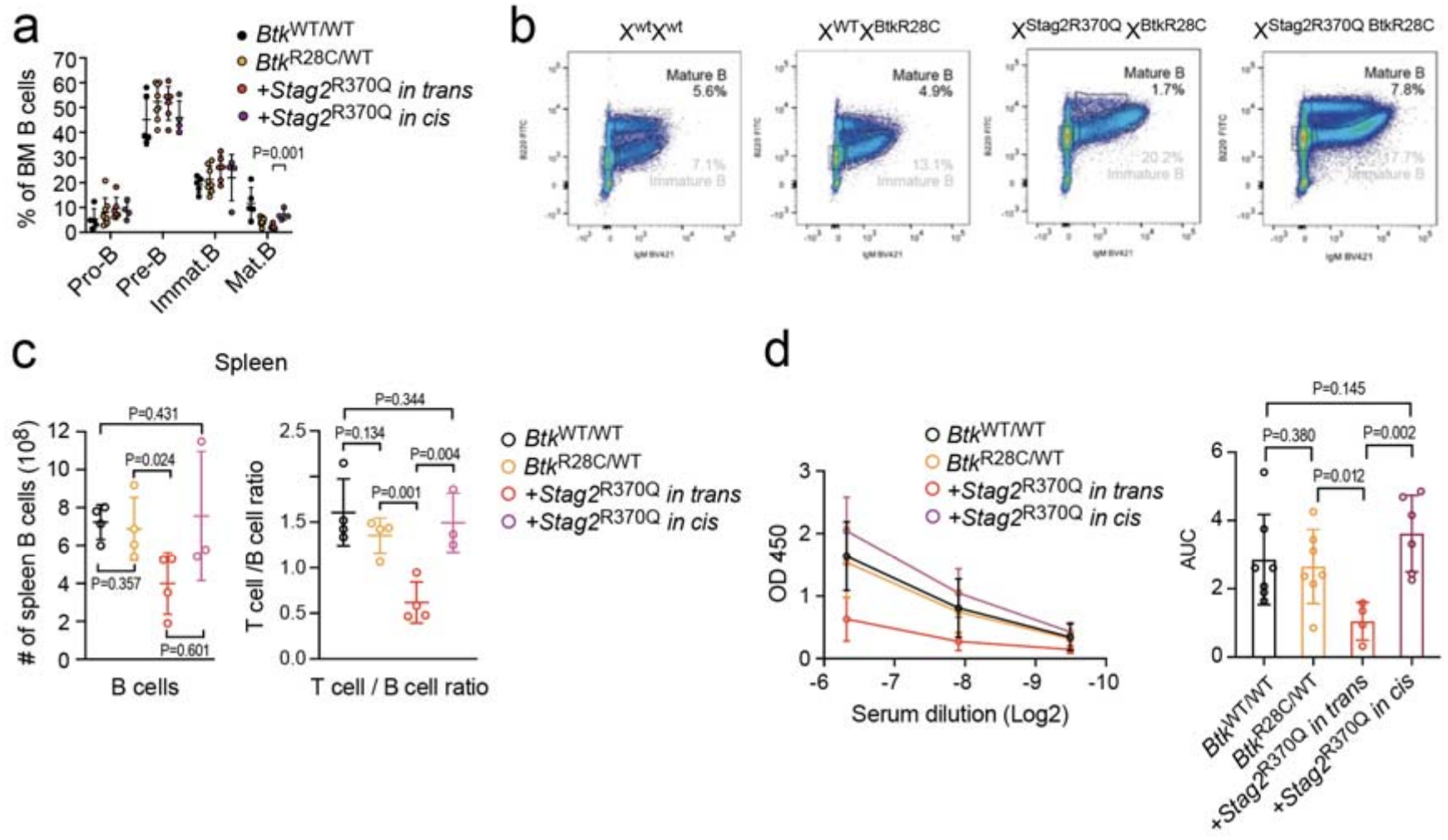
Competition alters the percentage of mature B cells in the bone marrow and spleen and T cell-independent antibody responses. a, Shown is the percentage of each developmental B cell stage relative to the total B220^+^ CD19^+^ BM B cell population in individual female mice with the indicated genotypes. Stats: 1-tailed unpaired T-test. Note that heterozygous *Btk*^WT/R28C^ female mice with a competition driver *in cis* show an increase in mature bone marrow B cells compared to *Btk*^WT/R28C^ female mice with a competition driver *in trans*. b, Gating strategy for bone marrow B cells. c, B cell numbers and B/T cell ratios in spleen. Stats: 1-tailed unpaired T-test d, NP-specific IgM/IgG antibody titres from Fig. 3f represented as AUC. Stats: 1-tailed unpaired T-test

**Extended Data Figure 4.**
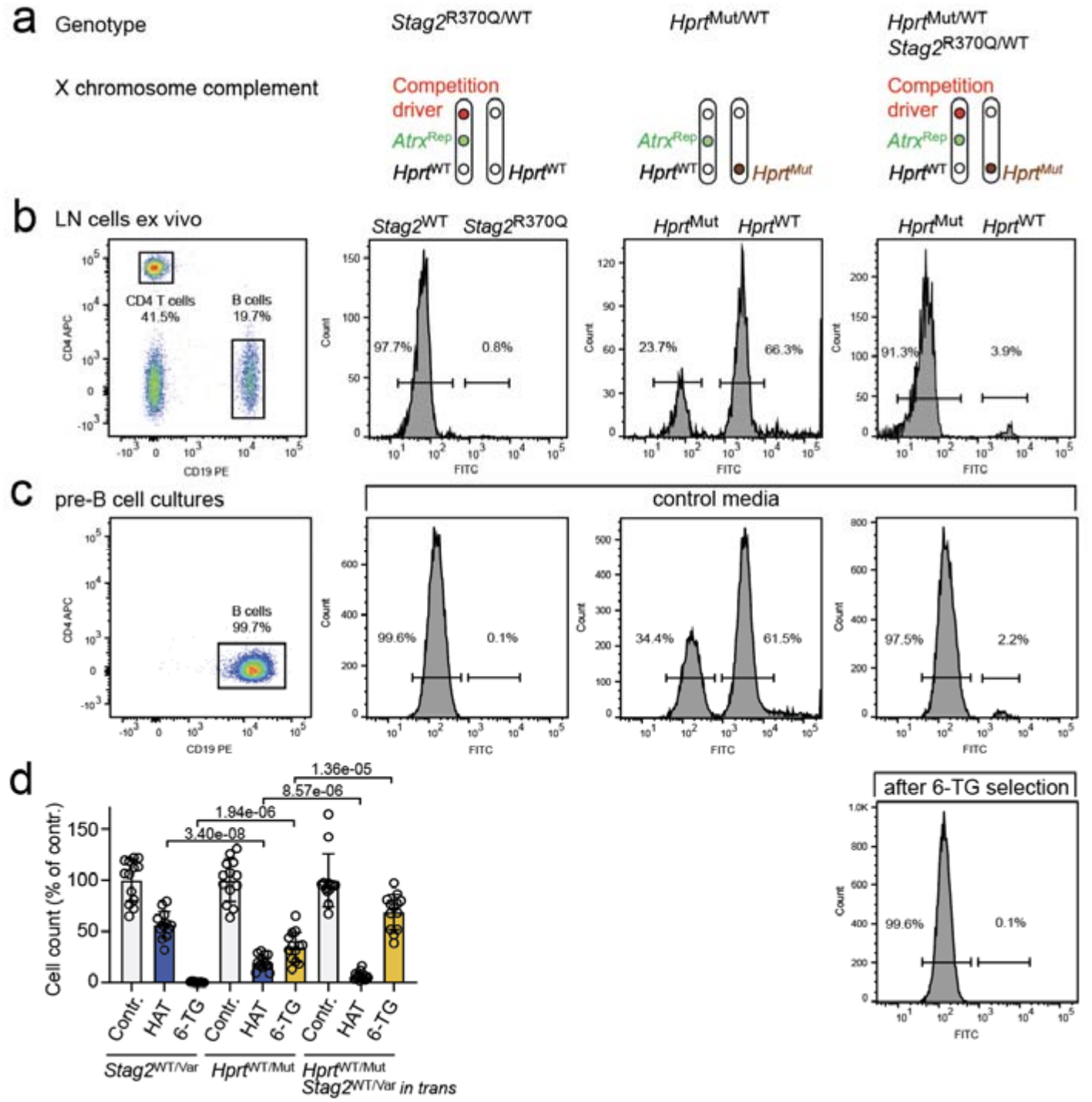
Competition determines the phenotypic manifestation of HPRT deficiency - *Atrx^Luc/βGal^* reporter and functional assays. a, Genotype and X chromosome complement. Green *Atrx*^Rep^: *Atrx^Luc/βGal^* reporter. b, *Atrx^Luc/βGal^* reporter assay for LN B cells of the indicated genotypes analysed for *ex vivo* c, Cultured pre-B cells uniformly express the B cell marker CD19. X chromosome usage as determined by the expression of an *Atrx^Luc/βGal^* reporter^48^ in pre-B cells cultured without HAT or 6-TG. Below: X chromosome usage of *Stag2*^WT/Variant^ *Hprt1* ^WT/Mut^ compound heterozygous pre-B cells *in trans* surviving after 4 days in 6-TG. d, Summary of cell counts shown in Fig. 4j normalisied to the mean cell number for each genotype in control media. Mean ± SD, statistical significance was determined by two-tailed T test. HAT: hypoxanthine aminopterin thymidine. Two biological replicates with 13 technical replicates per genotype and condition.

